# Records of human brain datasets in four public repositories rarely state what participants consented to

**DOI:** 10.64898/2026.12.21.775717

**Authors:** Jeyoon Choi, Maria Claudia Solarte Vasquez

## Abstract

Brain recordings from human participants are shared in public repositories and pooled for new analyses, including the training of machine-learning models. Whether a new use is permitted depends in part on the participants’ consent, which the user did not obtain and can learn about only from what is shared with the data. We asked whether the records of shared datasets say what participants consented to, where the conditions placed on users are written, and whether an item is recorded more often once the record has a place for it. We read the records and access terms of all 2,173 datasets of brain recordings from living participants in four repositories: OpenNeuro, DANDI, EBRAINS and the Donders Repository. Records stated what participants had consented to about sharing for 22 datasets, a scope of future use for 3 and withdrawal of shared data for none. In 98 sampled OpenNeuro datasets, the number stating consent to sharing rose from 4 to 8 when papers linked to the records were counted. Conditions on the user were common but written outside the record. Agreements attached to datasets or site-wide terms banned re-identification for all EBRAINS datasets, 136 of 226 Donders datasets and website downloads from OpenNeuro, and none of these texts stated what participants had consented to. In OpenNeuro, a structured field for ethics approval was filled at first deposit in 6 of 125 datasets created in the seven months before dataset pages offered a place for it and in 29 of 106 created in the seven months after, 11 of them by one depositor. Consent to sharing, which has no field, did not rise. The records rarely pass on to users what participants consented to, and neither of the two shared metadata standards of human neuroimaging has a place for it.

## Introduction

Human neuroimaging data are increasingly shared in public repositories.^1–4^ Brain-wide association studies need thousands of participants,^5, 6^ and predictive models built from brain data^7^ are estimated with large error bars when they are evaluated on small samples,^8^ so such work depends on data pooled from many laboratories. Shared data are also pooled to train machine-learning models. One model of brain dynamics was pre-trained on functional MRI data from 11,980 runs of 1,726 individuals in 34 OpenNeuro datasets, which its authors describe as collected and shared with consent.^9^

Consent is one of the conditions under which data from human participants are shared and reused. The Declaration of Helsinki asks that participants give free and informed consent to the collection, storage and foreseeable secondary use of identifiable or re-identifiable data, and that a research ethics committee approve secondary research where consent cannot be obtained.^10^ White and colleagues note that, in general and across most countries, participants’ consent is needed before de-identified data are shared,^11, 12^ and consent obtained at collection may restrict whether data can be deposited.^13^ What participants agree to varies. Consent to future research may be broad,^14^ dynamic^15^ or a meta consent in which participants choose how and when they will be asked,^16^ and variation in the type of consent has caused confusion about what research is permitted.^14^ In law, consent to take part in research is not the same as consent as the legal basis for processing personal data. The European Union’s General Data Protection Regulation (GDPR) lets research rest on other bases,^17^ and the routes to secondary research depend on the laws of individual member states^18, 19^ and differ across borders.^20^ In the United States, secondary research on data that are not identifiable falls outside the federal policy for the protection of human subjects.^21^

Brain data also carry a risk of re-identification. Face-recognition software matched faces reconstructed from research MRI to photographs of 70 of 84 participants.^22^ Removing facial features from images is partially reversible,^23^ and functional connectivity profiles identify individuals within a large group.^24^ The metadata of shared neuroimaging datasets carry a risk of their own.^25^ Analyses of the GDPR hold that neuroimaging data cannot, in most cases, be made anonymous. Under the GDPR’s definitions, nearly all processed neuroimaging data linked to a person can at most be pseudonymised,^26^ and Sant and Bajada argue that brain MRI data remain personal data under it.^27^ Law has begun to treat such data as a category of their own. In 2024 Colorado added biological data, including neural data, to the sensitive data of its privacy act.^28^ Ienca and Andorno note that brain data stored in repositories can be accessed without the person who generated them, and ask for what purposes and under what conditions such data can be used and what the limits to consent should be.^29^

A user of public brain data did not collect the participants’ consent and can learn its content only from what comes with the data. No law or repository policy that we read requires a dataset record to state what participants consented to, and this audit does not assess compliance with any of them. We measured what a user can learn instead. Among those who may have to judge whether a new use fits what participants consented to are a research ethics committee asked to approve a secondary analysis without new consent^10^ and a controller who, where processing rests on consent, must be able to demonstrate that the data subject consented (GDPR Article 7(1)).^17^ Where data are processed for a new purpose on a basis other than consent or law, the controller takes into account the context in which they were collected (Article 6(4)(b)).^17^ Writing on the earlier Data Protection Directive, the Article 29 Working Party read this context as the expectations participants could reasonably hold about further use.^30^ For scientific research this test has a smaller role, because further processing for research is not considered incompatible with the initial purposes (Article 5(1)(b)).^17^ Whether these provisions reach a user who obtains data from a public repository is a legal question we do not address.

Documentation standards ask what participants consented to. Datasheets for datasets ask whether the people in the data consented to its collection and use, for the exact language they consented to, and whether they were given a way to revoke consent.^31^ In genomics, the Data Use Ontology (DUO) codes the uses a consent permits.^32^ The record items of this audit follow these questions (Table 1): whether the record says what participants consented to about sharing, for which future uses, and whether shared data can be withdrawn from users who hold them. A record can give the answer to each in one sentence, even when the answer is that shared data cannot be recalled. The GDPR has counterparts to two of the items: participants may consent to certain areas of scientific research when the purpose cannot be fully identified at collection (Recital 33), and where processing rests on consent they may withdraw it at any time, although the right to erasure may be limited for scientific research (Articles 7(3) and 17(3)(d)).^17^

**Table 1.** Items, operational definitions and examples. Examples are verbatim, with the source in brackets. Ethics approval, consent mentioned and de-identification were coded with text rules; the other record items were judged by the first author.

| **Layer** | **Item** | **Definition** | **Counts (example)** | **Does not count (example)** |
|---|---|---|---|---|
| Record | Ethics approval documented | The record mentions an ethics committee, review board or approval, or the Declaration of Helsinki, or fills the ethics approval field (text rule; of 15 rule-positive records checked, 14 stated an approval). | (text rule) | (text rule) |
|  | Consent mentioned | The record uses the word consent (text rule). Statements that use other words, such as permission, are not counted. | (text rule) | (text rule) |
|  | Consent to sharing stated | The record says what participants, or those who consented for them, agreed to about sharing their data, or that some did not agree and their data were withheld. | “All participants provided written informed consent for public data sharing.” [ds007182<sup>100</sup>] | “Subjects provided written informed consent in accordance with the Declaration of Helsinki.” [ds004280<sup>101</sup>] |
|  | Scope of future use stated | The record says for which later uses or purposes participants gave consent. | “... provided informed consent to reuse their clinical data for research purposes.” [ds004944<sup>102</sup>] | “Data can be reused to answer questions about the functional involvement of medial temporal lobe subregions ...” [EBRAINS 7269d1a2<sup>103</sup>] |
|  | Withdrawal of shared data addressed | The record says whether data that have already been shared can be withdrawn or deleted at a participant’s request, through withdrawal of consent, a request for erasure or a duty on users to delete them. | (no record in the audit; the agreement clause under Withdrawal binds the user is the kind of statement that would count) | “... some were assigned to participants who did not consent or withdrew before data collection.” [ds008162<sup>52</sup>] |
|  | Re-identification ban in the record | The record asks users not to identify or contact participants. | “... users must not perform analyses aimed at re-identifying individual subjects.” [ds005531<sup>104</sup>] | “Participant identity was protected through automated defacing ...” [ds001415<sup>105</sup>] |
|  | De-identification described | The record describes defacing, anonymisation, pseudonymisation or skull stripping (text rule; other wordings, such as removal of facial features, are missed). | (text rule) | (text rule) |
| Attached agreement | Re-identification ban | The licence or agreement attached to the dataset forbids identifying or contacting participants. | “I will not attempt to establish the identity of or attempt to contact any of the included human subjects.” [RU-HD-2.0<sup>57</sup>] |  |
|  | No redistribution | The agreement forbids passing the data to others (EBRAINS agreement: to anyone beyond the user’s institution). | (coded from the agreement text) |  |
|  | Deletion after use | The agreement requires the user to delete the data after use. | (coded from the agreement text) |  |
|  | Purpose limited | The agreement limits use to a stated project or to scientific research. | (coded from the agreement text) |  |
|  | Withdrawal binds the user | If a participant withdraws, the user must stop using and delete the data. | “In the event that SUBJECT withdraws his/her permission ... RECIPIENT shall ... delete all copies” [RUMC-RA-DUA-1.0<sup>57</sup>] |  |
| Site-wide terms | Re-identification ban | The platform’s site-wide terms forbid users of its human datasets to re-identify participants. | “... neither I nor my collaborators will attempt to reidentify individuals ...” [OpenNeuro download agreement<sup>53</sup>] |  |

Jwa and Poldrack surveyed how neuroimaging repositories share data and found a spectrum, from fully open sharing to restrictions set by a data-sharing policy or a data use agreement.^33^ Tools for writing consent for sharing, and for coding its conditions, have been built. Open Brain Consent offers consent templates written for sharing, and OpenNeuro recommends them to depositors.^34, 35^ In genomics, consent conditions have been coded in controlled vocabularies such as the Consent Codes^36^ and, since 2018, as terms of DUO.^32^ DUO is one of a set of standards for access to genomic data.^37–39^ Audits that read datasets one by one found information on consent often missing, or did not record it. Of 94 public ophthalmic imaging datasets, 20 said whether patient consent had been sought,^40, 41^ and in public COVID-19 datasets used to develop medical artificial intelligence, information on ethical review or consent was frequently missing.^42^ Within neuroimaging, an audit of 288 electrophysiology datasets shared through NEMAR, a gateway to OpenNeuro, recorded funding, ethics approval, linked publications and recording equipment but not consent.^43^ Audits of data availability found that a minority of papers deposited data in a repository and that data promised on request were often not provided.^44–46^

A repository’s policy does not show what each dataset carries. A condition placed on a user may be written in the record of the dataset, in an agreement attached to it or in the platform’s site-wide terms, and the policy does not say which of these a user meets or whether any of them says what participants consented to. The FAIR principles ask that data be released with a clear and accessible usage licence,^47, 48^ but a licence states the depositor’s terms, not what participants consented to. A record may also say nothing about consent because it has no field for it. The dataset description of the Brain Imaging Data Structure (BIDS), against which OpenNeuro validates every upload,^35, 49^ has no field for consent, and its only field for the terms of use is a recommended licence.^50^ If the lack of a place is part of the reason, an item should be recorded more often once the standard gains a field for it and the dataset page an entry, and an item without a field should not.

We read the records and access terms of every dataset of individual brain recordings from living human participants in four repositories, 2,173 datasets in all: OpenNeuro and DANDI, hosted in the United States, and EBRAINS and the Donders Repository, hosted in the European Union (EU). The four are domain repositories for human brain data whose records can be retrieved in full through public interfaces, and they range from open release under a public-domain dedication to registered and controlled access. Archives that grant access only to approved projects, and generalist repositories, were not included. We asked three questions. First, does the record state what participants consented to about sharing, future use and withdrawal (Table 1)? Second, which conditions are placed on the user, and are they written in the record, in an agreement attached to the dataset or in the platform’s site-wide terms? Third, is an item recorded more often once the record has a place for it? In OpenNeuro, BIDS defined an optional field for ethics approval on 14 April 2020 and OpenNeuro merged an entry for it into its dataset pages on 17 November 2020, while consent to sharing has no field. The prediction is a rise in the ethics field and none in consent to sharing or in the funding field, which the page already showed. A rise in all three would point to a general change in how records are written. This question is exploratory, and its dates come from the BIDS release history and the OpenNeuro code history, not from the data. To see whether a place for consent exists, we read the shared metadata standards and searched the records for terms of DUO. In addition to the three questions, we read the papers linked to a sample of OpenNeuro records and compared datasets derived from the Human Connectome Project with the project’s terms. We also compared the four platforms with one another and, within OpenNeuro, datasets by the country of the depositing institution. We counted how often OpenNeuro datasets are reused and for what. The first question could be answered for every dataset, and for nearly all of them the answer was no.

## Results

### The corpus and its access models

On 4 November 2026 the four repositories held 2,173 datasets that contain individual-level recordings of the brain from living human participants: 1,810 in OpenNeuro, 47 in DANDI, 90 in EBRAINS and 226 in the Donders Repository (Supplementary Table S1). OpenNeuro released 1,781 datasets (98%) into the public domain (Fig. 1a, Table 2). Of these, 1,727 named a public-domain licence, and 54 named none and were counted as CC0, the Creative Commons public-domain dedication (Methods). DANDI released 43 of 47 under an attribution licence. EBRAINS placed 42 of 90 under registered or controlled access, held 31 closed or under embargo, and released 9 under an attribution licence, 3 under CC0 and 5 under a non-commercial licence. These 17 openly licensed datasets still require an EBRAINS account and acceptance of its terms.^51^ The Donders Repository placed 151 of 226 (67%) under a data use agreement, 136 of them under an agreement for human data and 15 under the agreement for non-human or non-identifiable human data. Of the rest, 25 were released under CC0, 36 under an attribution licence and 14 under a non-commercial licence.

**Fig. 1.**
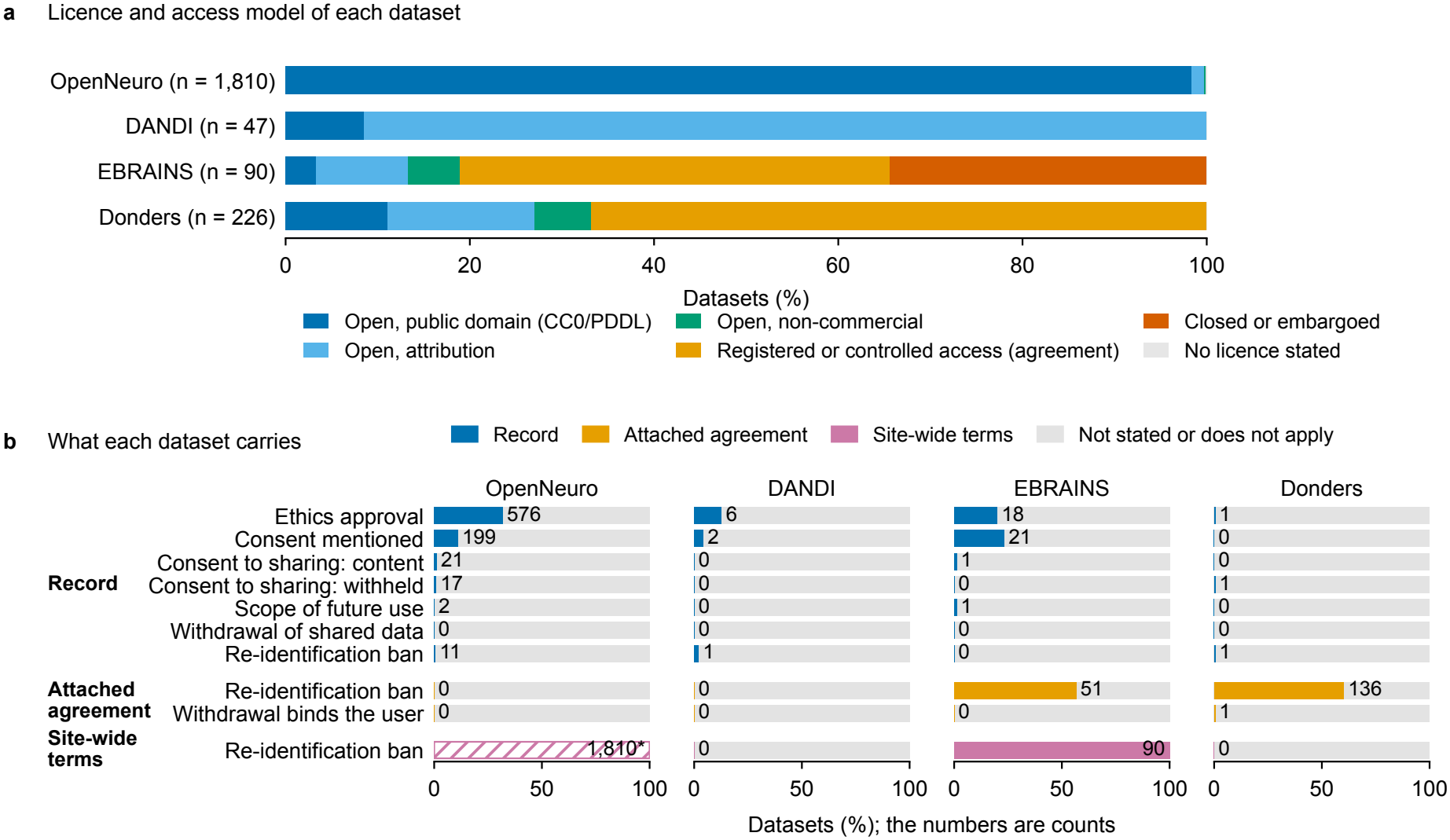
Where conditions on reuse are written. (a) Licence and access model of each dataset, by repository. Public domain includes 54 OpenNeuro datasets with an empty licence field, counted as CC0 (a few of the earliest may carry PDDL or CC-BY). Registered or controlled access means a dataset-specific agreement accepted through an account or a signed request; EBRAINS datasets outside it still require an EBRAINS account. (b) Number of datasets whose record states each item, and number bound by a re-identification ban or withdrawal clause in an attached agreement or in the platform’s site-wide terms. Consent to sharing is split into records that say what participants consented to (content) and records that say only that data from participants who did not consent were withheld (withheld). Bar length is the share of the repository’s datasets and the number at each bar is the count; 95% Wilson intervals for these shares are in Table 2. Site-wide terms take one value per platform. OpenNeuro’s apply only to downloads from its website (hatched bar, asterisk).

**Table 2.** What each record and access term carries, by repository. Number of datasets, with percentage and 95% Wilson interval in parentheses. Site-wide terms apply to every dataset a platform serves. OpenNeuro’s apply to downloads from its website, not to downloads from Amazon S3, through DataLad or with the command-line tool. Public domain includes 54 OpenNeuro datasets with an empty licence field, counted as CC0 because OpenNeuro releases all newly published datasets and new versions under CC0; a few of the earliest may carry PDDL or CC-BY. Under No licence stated, the two OpenNeuro records fill the licence field with text that names no licence. The row on what participants consented to leaves out records that say only that data from participants who did not consent were withheld. Ethics approval and de-identification come from text rules; among datasets with near-miss sentences the de-identification rule missed 4 of 15, so that row is a lower bound.

| **Layer** | **Item** | **OpenNeuro (n = 1,810)** | **DANDI (n = 47)** | **EBRAINS (n = 90)** | **Donders (n = 226)** |
|---|---|---|---|---|---|
| Access model | Public domain | 1,781 (98.4; 97.7–98.9) | 4 (8.5; 3.4–19.9) | 3 (3.3; 1.1–9.3) | 25 (11.1; 7.6–15.8) |
|  | Open, attribution | 24 (1.3; 0.9–2.0) | 43 (91.5; 80.1–96.6) | 9 (10.0; 5.4–17.9) | 36 (15.9; 11.7–21.3) |
|  | Open, non-commercial | 3 (0.2; 0.1–0.5) | 0 (0.0; 0.0–7.6) | 5 (5.6; 2.4–12.4) | 14 (6.2; 3.7–10.1) |
|  | Registered or controlled | 0 (0.0; 0.0–0.2) | 0 (0.0; 0.0–7.6) | 42 (46.7; 36.7–56.9) | 151 (66.8; 60.4–72.6) |
|  | Closed or embargoed | 0 (0.0; 0.0–0.2) | 0 (0.0; 0.0–7.6) | 31 (34.4; 25.4–44.7) | 0 (0.0; 0.0–1.7) |
|  | No licence stated | 2 (0.1; 0.0–0.4) | 0 (0.0; 0.0–7.6) | 0 (0.0; 0.0–4.1) | 0 (0.0; 0.0–1.7) |
| Record | Ethics approval documented | 576 (31.8; 29.7–34.0) | 6 (12.8; 6.0–25.2) | 18 (20.0; 13.0–29.4) | 1 (0.4; 0.1–2.5) |
|  | Consent mentioned | 199 (11.0; 9.6–12.5) | 2 (4.3; 1.2–14.2) | 21 (23.3; 15.8–33.1) | 0 (0.0; 0.0–1.7) |
|  | Consent to sharing stated | 38 (2.1; 1.5–2.9) | 0 (0.0; 0.0–7.6) | 1 (1.1; 0.2–6.0) | 1 (0.4; 0.1–2.5) |
|  | Consent to sharing, saying what participants consented to | 21 (1.2; 0.8–1.8) | 0 (0.0; 0.0–7.6) | 1 (1.1; 0.2–6.0) | 0 (0.0; 0.0–1.7) |
|  | Scope of future use stated | 2 (0.1; 0.0–0.4) | 0 (0.0; 0.0–7.6) | 1 (1.1; 0.2–6.0) | 0 (0.0; 0.0–1.7) |
|  | Withdrawal of shared data addressed | 0 (0.0; 0.0–0.2) | 0 (0.0; 0.0–7.6) | 0 (0.0; 0.0–4.1) | 0 (0.0; 0.0–1.7) |
|  | Re-identification ban | 11 (0.6; 0.3–1.1) | 1 (2.1; 0.4–11.1) | 0 (0.0; 0.0–4.1) | 1 (0.4; 0.1–2.5) |
|  | De-identification described | 295 (16.3; 14.7–18.1) | 1 (2.1; 0.4–11.1) | 20 (22.2; 14.9–31.8) | 4 (1.8; 0.7–4.5) |
| Attached agreement | Re-identification ban | 0 (0.0; 0.0–0.2) | 0 (0.0; 0.0–7.6) | 51 (56.7; 46.4–66.4) | 136 (60.2; 53.7–66.3) |
|  | No redistribution | 0 (0.0; 0.0–0.2) | 0 (0.0; 0.0–7.6) | 51 (56.7; 46.4–66.4) | 151 (66.8; 60.4–72.6) |
|  | Deletion after use | 0 (0.0; 0.0–0.2) | 0 (0.0; 0.0–7.6) | 50 (55.6; 45.3–65.4) | 13 (5.8; 3.4–9.6) |
|  | Purpose limited | 0 (0.0; 0.0–0.2) | 0 (0.0; 0.0–7.6) | 0 (0.0; 0.0–4.1) | 17 (7.5; 4.7–11.7) |
|  | Withdrawal binds the user | 0 (0.0; 0.0–0.2) | 0 (0.0; 0.0–7.6) | 0 (0.0; 0.0–4.1) | 1 (0.4; 0.1–2.5) |
| Site-wide terms | Re-identification ban | website downloads only | none | all datasets | none |
| Any layer | Re-identification ban | 11 (0.6; 0.3–1.1); all, for website downloads | 1 (2.1; 0.4–11.1) | 90 (100.0; 95.9–100.0) | 137 (60.6; 54.1–66.8) |

### The record rarely states what participants consented to

Ethics approval was documented in 576 of 1,810 OpenNeuro records (32%), 6 of 47 DANDI records (5 in the ethics field, 1 in the text), 18 of 90 EBRAINS records and 1 of 226 Donders records (Fig. 1b, Table 2). These counts come from a text rule. Of 15 rule-positive records checked, 14 stated an approval, and in 7 records every sentence the rule counted named the Declaration of Helsinki, which is not itself an approval. The word consent appeared in 199, 2, 21 and 0. The one Donders record that states consent to sharing is worded in terms of permission.

Consent to sharing was stated in 40 of 2,173 records (1.8%; OpenNeuro 38, Donders 1, EBRAINS 1, DANDI 0). Eighteen of the 40 (OpenNeuro 17, Donders 1) said only that data from participants who had not consented to sharing were withheld. The remaining 22 stated what participants had consented to. Two further statements were judged ambiguous, one because “publication” could mean release of the data or publication of results and one because the record did not say whose permission to share was missing. Counting them gives 42. Under the second coder’s labels the count would be 37. The second coder also marked 1 of 120 random unmarked candidate sentences, which across all unmarked candidates would add about 4 sentences (Methods). A scope of future use was stated in 3 records (OpenNeuro 2, EBRAINS 1). The two coders agreed on 1 of the 3 sentences that either of them marked for this item (Methods), so this count is uncertain. No record said whether shared data could be withdrawn (0 of 2,173; upper 95% bound 0.18%, which holds only as far as the candidate net found such statements).

Papers linked from the records added a few statements, and other sources almost none. In a random sample of 100 OpenNeuro datasets, 98 of them in the corpus, 4 records stated consent to sharing (4.1%, 95% CI 1.6–10.0%). Of the 98 records, 40 linked a paper that reported the dataset, and 34 of these papers could be read. Four of them stated consent to sharing, all for datasets whose records did not, so 8 of the 98 datasets (8.2%, 4.2–15.3%) stated it in the record or the linked paper (an upper estimate; Methods). No paper stated a scope of future use or withdrawal. In 30 randomly chosen Donders collections, the landing page added nothing on ethics approval, consent or re-identification to the DataCite description that was audited. One EBRAINS record named a consent form deposited with the data. Among the files of the OpenNeuro and DANDI datasets, outside the participant folders, only one dataset held files named as consent documents: two consent forms of ds008162,^52^ whose record already stated consent to sharing.

What a record contains differs by repository: the README and dataset description in OpenNeuro, the draft metadata in DANDI, the Knowledge Graph text and the data descriptor in EBRAINS, and the DataCite description in the Donders Repository. Comparisons across repositories describe what each repository’s public interface returns. Consent to sharing did not differ clearly across repositories, in raw counts (permutation test, *q* = 0.21) or given the length of the record (penalised likelihood-ratio test in a Firth logistic model, *q* = 0.07; Supplementary Table S5). These comparisons are descriptive and rest on one positive record each in EBRAINS and Donders. The 38 positive records in OpenNeuro came from 30 different last authors, none of whom accounted for more than 4 (Methods).

### Conditions on the user are written mostly outside the record, in agreements and site-wide terms

A ban on re-identifying participants appeared in 13 records (OpenNeuro 11, DANDI 1, Donders 1). The ban applied to far more datasets through two other layers (Fig. 1b, Table 3).

**Table 3.** Site-wide terms of each platform, as read on 5 and 6 November 2026. The texts are listed with their versions and SHA-256 in MANIFEST_third_party.csv of the deposit.

| **Repository** | **Instrument** | **How a user accepts it** | **In force since** | **Re-identification** | **What the depositor must ensure** | **Withdrawal route** |
|---|---|---|---|---|---|---|
| OpenNeuro | Click-through download agreement on the website | Clicking ‘I Agree’ once on the website; stored in the browser (localStorage), no account needed; the user guide also lists Amazon S3, DataLad and the command-line tool as download routes, which do not pass through the website agreement | 2023-11-25 (first commit of the agreement) | Users will not attempt to reidentify individuals, will not recontact them, and will notify OpenNeuro staff | Owner has the ethics permissions to share publicly; no HIPAA identifiers; dataset not subject to GDPR; CC0 after a grace period | No route found in the terms or FAQ |
| DANDI | Terms of Use v1.0.1 (‘use of DANDI denotes agreement’) | Use of the site | not stated in the terms | No re-identification clause; users must respect the licence | Sensitive personal data must be anonymised or fully consent cleared | Withdrawal of a dataset is exceptional, requested by the uploader, and leaves a tombstone page |
| EBRAINS | Access Policy v1.3 (all users of human datasets); Data Use Agreement v1.0 for registered access | EBRAINS account and acceptance of the terms at registration (Access Policy section 4: without an account, only non-human, aggregated or post-mortem human data are public) | 2022-04-20 (Access Policy v1.3) | Users may not re-identify, or attempt to re-identify, data subjects | Provider documents consent (including to sharing on international infrastructures) and ethics approval | Data subjects’ requests, including withdrawal of consent, are the data provider’s responsibility |
| Donders | Radboud Data Repository policy v1.0 (2025); user terms set per collection | Licence or agreement chosen for each collection | 2025-03-06 (policy in effect) | No site-wide re-identification clause; the ban sits in the human-data agreements | Collection manager ensures all necessary rights and consents to deposit and publish | Retraction on request when published under a wrong access level, licence or agreement |

The first is an agreement attached to the dataset. The Donders Repository attached one with this ban to 136 of 226 datasets (60%), and EBRAINS to 51 of 90 (57%; 50 under its own data use agreement and 1 under a Donders agreement). In EBRAINS the agreement followed the access level listed in the Knowledge Graph and was attached to none of the 17 datasets listed with free access (Methods). EBRAINS’s Access Policy nevertheless requires an account and acceptance of its terms for all human data other than aggregated or post-mortem data,^51^ so free access here means access without a separate agreement, not without registration. Without the 31 closed or embargoed EBRAINS datasets, 59 remain, of which 40 carry a ban in the record or an attached agreement and 1 states consent to sharing.

The second is the platform’s site-wide terms. OpenNeuro’s website shows users an agreement, accepted with one click, in which they affirm that they will not attempt to re-identify participants and that, if participants’ identities become known to them, they will not recontact them.^53^ EBRAINS forbids all users of its human datasets to re-identify data subjects.^51^ The site-wide terms of DANDI^54^ and of the Radboud Data Repository^55^ contain no such clause. Counting all three layers, a ban applied to 90 of 90 EBRAINS datasets, 137 of 226 Donders datasets and 1 of 47 DANDI datasets, and to downloads of all 1,810 OpenNeuro datasets made through its website.

Donders and EBRAINS users accept the ban through a registered account or a signed request. OpenNeuro users accept it with one click on the website, and the acceptance is stored in their browser. OpenNeuro’s user guide also lists Amazon S3, DataLad and its command-line tool as download routes,^56^ and none of them passes through the website agreement.^53^ The agreement first appeared in OpenNeuro’s code on 25 November 2023.^53^ The date it reached the website is not recorded in the sources we read, and downloads made before then did not pass through it. Whether OpenNeuro’s terms bind these downloads in another way is a legal question we did not examine. The licence that accompanies 98% of OpenNeuro datasets, CC0, waives the depositor’s copyright and related rights and so sets no copyright condition on who may use the data or for what.^35^ CC0 is not a statement about data protection.

Other conditions appeared only in attached agreements.^57, 58^ Passing the data on was forbidden for 151 Donders datasets, for 50 EBRAINS datasets beyond the user’s institution (EBRAINS agreement) and for 1 EBRAINS dataset under a Donders agreement. Deletion after use was required for 13 Donders and 50 EBRAINS datasets, and use was limited to a stated purpose for 17 Donders datasets. Under one Donders agreement, which covered 1 of 2,173 datasets, a participant’s withdrawal obliges the user to stop using and to delete the data. The platforms’ own routes for removing a dataset (a tombstone page in DANDI, retraction in the Radboud Data Repository, data-subject requests handled by the data provider in EBRAINS) do not reach copies that users already hold. Between our retrieval on 4 November and 27 November 2026, OpenNeuro deleted two of the audited datasets. Its interface gave the reason as duplication for one and subject privacy for the other, which had been created on 18 October 2026. Neither record had said whether shared data could be withdrawn.

Of the 2,173 records, 36 named the Human Connectome Project,^59^ and 10 of them shared data derived from it (EBRAINS 6, OpenNeuro 3, Donders 1). The project’s open-access terms forbid attempts to identify or contact participants and allow original and derived data to be redistributed only under the same terms.^60^ Two of the 36 records, both among the 10, referred to these terms. The records of the other 8 derived datasets, released under CC0 (3), CC BY-NC-SA (2), CC BY-SA (1), CC BY-NC (1) or the EBRAINS data use agreement (1), did not refer to them. Whether the project’s terms bind each of these derivatives, which differ in how much of the source data they carry, was not assessed.

All four platforms make the depositor responsible for consent or ethics permission to share (Table 3). OpenNeuro asks for an affirmation,^61^ EBRAINS for documentation, and DANDI and the Radboud Data Repository for an assurance under their policies. OpenNeuro’s terms also ask the uploader to affirm that the dataset is not subject to GDPR protections.^61^ In a change merged on 6 January 2020, OpenNeuro added a notice to its upload page that it could not accept datasets protected by the GDPR,^62^ and its resource paper states that data collected in countries covered by the GDPR cannot at present be shared through it.^35^ None of the four platforms passes on to the user the content of the consent that the depositor obtained.

### A vocabulary for consent conditions exists but covers only part of them

DUO, which drew on the Consent Codes,^32, 36^ codes the uses a consent permits and the conditions attached to them.^32, 39^ No record among the 2,173 carried a DUO term, the words “data use ontology”, or a reference to Open Brain Consent (upper 95% bound 0.18%, conditional on the search patterns). In a census of February 2021, DUO terms annotated 1,021 datasets in the European Genome-phenome Archive, 700 at the Sanger Institute, 568 at Health Data Research UK and 225 at the Broad Institute, and a further 203,900 annotations came from one biobank network that counts each sample as a dataset.^32^ DUO terms matched 93% of the data use limitations recorded in dbGaP.^63^

Consent Codes have been implemented in single neuroscience resources, such as the C-BIG Repository of the Montreal Neurological Institute, which shares brain images together with samples and clinical data.^64^ The shared metadata standards of neuroimaging have no field for DUO terms yet. The dataset description of BIDS has no field for consent or withdrawal.^50^ Open Brain Consent posted a mapping of its consent forms to DUO terms in March 2026, so far only in the development version of its documentation.^65, 66^ The same page notes that DUO has no term for a ban on re-identification.^65, 66^ DUO’s documentation states that it does not cover data subjects’ rights,^67^ which under the GDPR include withdrawal of consent.^17^ The next version of openMINDS (v6), the metadata framework developed in the Human Brain Project and EBRAINS, lets a dataset version name the usage agreement that applies to it, recorded with its name, jurisdiction and template, but has no property for what participants consented to or for clauses on re-identification or withdrawal.^68^

### Recording of ethics approval rose after the field and a place for it appeared

In OpenNeuro, ethics approval recorded in the EthicsApprovals field of the dataset description was rare before late 2020. Of 439 datasets created before 17 November 2020, 12 (2.7%) had it in their latest snapshot and 6 (1.4%) in their first. BIDS defined the field as optional on 14 April 2020,^69^ and OpenNeuro added an editable entry for it to its dataset pages in a change merged on 17 November 2020.^70^ We compared three windows of 217 days, the interval between the two dates. At first deposit (the first snapshot), the field was filled in 0 of 71 datasets created before the BIDS release, 6 of 125 created between the BIDS release and the OpenNeuro entry (4.8%) and 29 of 106 created after the entry (27.4%). In the latest snapshot the figures were 2, 8 and 35 (2.8%, 6.4% and 33.0%). Between the last two windows the odds of a filled field at first deposit rose 7.47-fold (95% CI 2.29–24.35, standard errors clustered by depositor; Fig. 3c). Eleven of the 29 datasets came from one depositor within three days. Without that depositor’s datasets, the odds rose 4.64-fold (1.72–12.52). The funding field, which the page had displayed before, did not change clearly (1.33, 0.66–2.66; filled at first deposit in 38%, 50% and 57%). The ethics field was filled in 42% of datasets created in 2024 and 2025, and in 37% at first deposit (Fig. 3a, Supplementary Table S3).

Across all years, an interrupted time-series model with the field read from the latest snapshot gave a rise in the odds of a filled field at the OpenNeuro date (odds ratio 3.6, 95% CI 1.5–8.8; Fig. 3a). Because later edits also fill the field, the latest snapshot overstates filling at deposit (8 of the 106 datasets of the first window after the entry had it only later). The estimate held with standard errors clustered by depositor, with adjustment for recording modality and depositor country, and when any one depositor was left out. It did not hold when the seven months between the two dates were given a slope of their own (1.23, 0.36–4.19) or when each depositor contributed only its earliest dataset (2.07, 0.76–5.69). With the field read at first deposit and datasets created from the BIDS release on, the model gave no step when the seven months between the two dates had a slope of their own (1.03, 0.28–3.75) and a rise when they were held flat (5.18, 2.02–13.24; every model in Supplementary Table S3). Filling of the field rose over the months in which it entered the standard and the dataset page. In these models a step at the page entry could not be distinguished from a steep rise that began with the BIDS release. Part of the rise came from a few depositors (without the one that deposited 11 datasets with the field filled, the main estimate was 3.12, 1.28–7.61). The funding field did not change in level at the OpenNeuro date in any model (main model 1.06, 0.70–1.61). Ethics approval stated only in free text (1.0–8.5% in every calendar half-year from 2018) and consent to sharing, for which no field exists (0–4.3%; Supplementary Table S3), did not change detectably either (odds ratios 0.71 and 0.49, both intervals including 1; Fig. 3b).

Taking the BIDS release as the only break gave a rise for the ethics field (7.3, 1.5–34.5) and none for the funding field (1.43, 0.88–2.33). Consent to sharing fell at that date (0.08, 0.02–0.45). This fall rests on few positive records in an item without a field, and we do not read it as an effect of the BIDS field.

DANDI’s metadata schema also contains an ethics approval field, and its web metadata editor has an Ethics Approvals section that the documentation highly recommends filling.^71^ The field was filled in 5 of 47 datasets, with no clear trend across years (odds ratio per year 1.13, *p* = 0.67). The schema that EBRAINS uses (openMINDS v3) requires an ethics assessment for every dataset version,^68^ chosen from four controlled terms (EU compliant, EU compliant+, US compliant, not required).^72^ The public search interface through which we retrieved EBRAINS records does not return this value, and the full Knowledge Graph interface requires an account.

### Country of origin and the record

The country of the depositing institution was resolved for 812 of 1,810 OpenNeuro datasets (45%): 182 from the EU or the European Economic Area (EEA), 360 from the United States and 270 from elsewhere. OpenNeuro’s terms ask uploaders to affirm that the dataset is not subject to GDPR protections (above), so its EU/EEA datasets are a selected group. The resolution route also favoured records that document ethics approval, so the resolved datasets are not a random sample of OpenNeuro (Methods). No item differed between EU/EEA and US datasets after correction for the false discovery rate (Fig. 2a, Supplementary Table S2). The intervals for the rare items were wide. Consent to sharing was stated in 4.4% and 1.7% (odds ratio 2.71, 95% CI 0.93–7.94), and in 5.8% and 1.3% when countries taken from funding statements were left out (*q* = 0.07). The access model did not differ: 180 of 182 EU/EEA datasets and 358 of 360 US datasets were in the public domain.

**Fig. 2.**
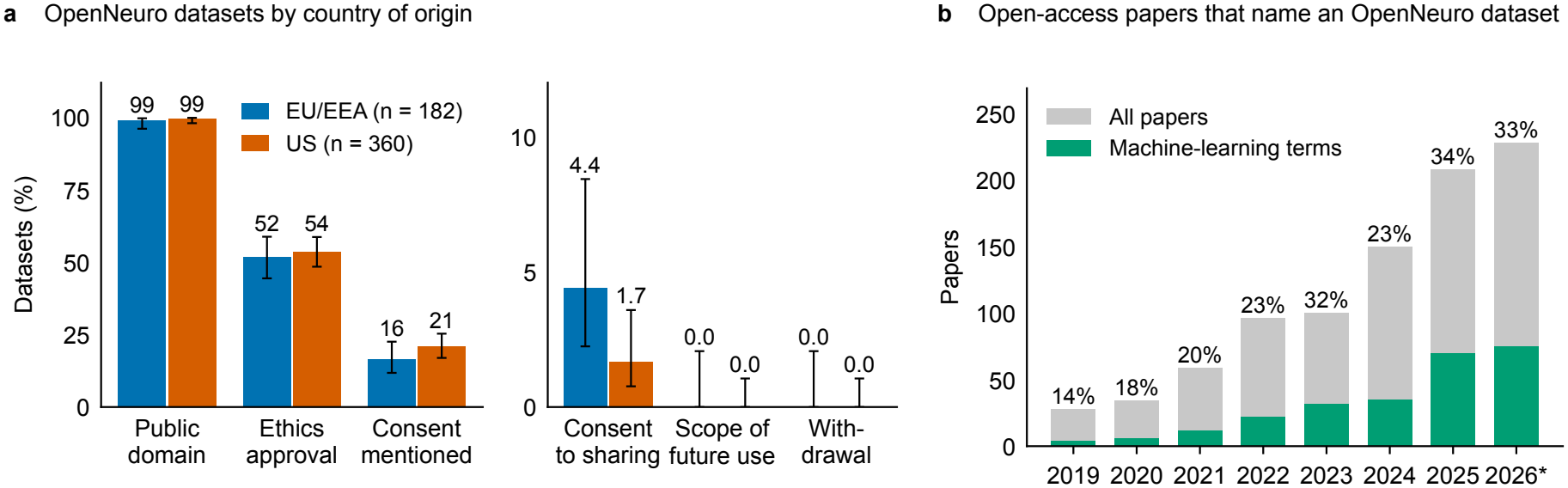
Country of origin and reuse in OpenNeuro. (a) OpenNeuro datasets whose depositing institution was in the EU or EEA (n = 182) or in the United States (n = 360). Share with a public-domain licence and share whose record states ethics approval, mentions consent, or states consent to sharing, scope of future use or withdrawal of shared data; the last three are drawn on their own scale. Numbers above the bars are percentages. Error bars are 95% Wilson intervals; for items with no positive dataset, only the interval is drawn (upper bound 2.1% for EU/EEA, 1.1% for US). Tests are in Supplementary Table S2. (b) Open-access papers in Europe PMC that name an audited OpenNeuro dataset, by year of publication, and those among them whose title, abstract or keywords name a machine-learning method, with their share above each bar. The shares are those of the keyword screen, which undercounts; corrected over all years, the share is about 45% (Results). 2026* is 1 January to 4 November. Of the 916 papers, 9 published before 2019 and 4 without a year are not shown.

### Reuse

Europe PMC full text named 607 of the audited OpenNeuro datasets in 916 open-access papers, and 12 of these datasets stated consent to sharing in their record (2.0%). A keyword screen flagged papers whose title, abstract or keywords named a machine-learning method: 28% of the 912 papers with a year of publication, from 14% in 2019 (4 of 28) to 33% in 2026 to 4 November (75 of 228) (Fig. 2b). A check against the full text of 60 papers, 52 of them about datasets in the present corpus, showed that the screen undercounts: 25 of 30 flagged and 9 of 30 unflagged papers used a supervised or learned predictive model. Corrected with these two rates, about 45% of the 912 papers did (95% interval 33–58%). The rates come from papers pooled across years, so the correction is not made year by year. Of the 224 datasets named in papers with machine-learning terms, 5 stated consent to sharing. The 34 OpenNeuro datasets on which one model of brain dynamics was pre-trained^9^ are all in the corpus and all in the public domain. None of their records states consent to sharing (one ambiguously), and one mentions consent.

Of the 60 papers, 51 analysed the dataset they named, and the other 9 described the authors’ own data, a tool or a challenge. The download agreement first appeared in OpenNeuro’s code on 25 November 2023, and 326 of the 916 papers were published before 2024. A paper is published after its data were downloaded, so more papers than these may rest on downloads made before the agreement.

## Discussion

The record almost never says what participants consented to. Consent to sharing was stated for 40 of 2,173 datasets (37 under the second coder’s labels), and only 22 of these statements said what participants had consented to. A scope of future use was stated for 3 datasets, and withdrawal of shared data for none. Conditions placed on the user were common but were written mostly outside the record, in attached agreements and site-wide terms. None of them stated what participants had consented to. Only one dataset carried an agreement that passed a participant’s withdrawal on to users who already held the data, and 8 of the 10 records of data derived from the Human Connectome Project did not refer to its terms. In OpenNeuro, the ethics approval field was filled more often after it entered the standard and the dataset page, and consent to sharing, which has no field, did not rise.

A user of a typical OpenNeuro dataset meets two conditions: the licence, CC0, which sets no copyright condition on who may use the data or for what,^35^ and the download agreement on the website, which forbids re-identification and recontact of participants whose identity becomes known. Neither says whether the participants consented to the use the user has in mind. Of the 607 OpenNeuro datasets named in open-access papers, 12 stated consent to sharing, and an estimated 45% (95% interval 33–58%) of the 912 papers with a year of publication that named them used a supervised or learned predictive model. The authors of one model pre-trained on 34 OpenNeuro datasets describe the data as shared with consent,^9^ yet none of those records clearly says what that consent covered.

One could hold that the depositor’s statement of permission is enough. Every platform makes the depositor responsible for the permission to share (Table 3), and OpenNeuro pairs the depositor’s affirmation with a CC0 dedication, which could be read as a coarse statement that any use is permitted. DUO has a term for data without restriction (DUO_0000004).^67^ That reading takes the depositor’s licence for the participants’ consent. The two can differ, because consent may cover sharing without covering every later use. A record that stated the scope, even as a single term, would let a user or an ethics committee check the scope instead of inferring it. Who may use the data, for what purposes and for how long are the points that Yuste and colleagues would have a consent procedure for neural data specify,^73^ and a record could carry them. Where reuse amounts to profiling, which the Council of Europe defines as automated processing, including by machine learning, that evaluates personal aspects of an individual, its recommendation asks those who acquire data from a third party to obtain the documentation needed to check the data and their relevance to the purpose of the processing.^74^ For what participants consented to, the record is where such documentation would be found.

A ban on re-identification was accepted through an account or a signed request in the Donders Repository and EBRAINS, with a click stored in the browser on the OpenNeuro website, and was absent from DANDI’s site-wide terms. With two repositories on each side, jurisdiction and platform are confounded in this audit. Within OpenNeuro, no item differed between datasets from the EU or EEA and from the United States, although the intervals for the rare items were wide. Terms accepted with a click, whether at registration or before a download, are seldom read. When joining a fictitious social network, participants spent a median of about 14 seconds on terms of service several thousand words long.^75^ We did not test whether any form is enforced.

The rise in the OpenNeuro ethics field matches the prediction stated with the third question, but the test is weak. The funding field, which the page already showed, did not change clearly. Consent to sharing did not change detectably at the page entry. Trend models did not distinguish a step at the page entry from a rise that began with the standard. Part of the rise came from a few depositors, and the rise was observed in one repository.

Elsewhere a place did not always lead to recording. DANDI’s web editor offers an Ethics Approvals section, yet the field was filled for 5 of 47 datasets. Evidence from journals on the reporting of methods is mixed. A checklist that Nature journals required authors to complete was followed by better reporting, which matched articles from other publishers did not show.^76^ Asking authors for a completed checklist, in a randomised trial, did not improve full compliance with the ARRIVE guidelines for reporting animal research.^77^ EBRAINS requires an ethics assessment for every dataset, but its public search does not show it.

Consent conditions have no such place, and a place may not suffice for them. One possible reason is that an ethics approval is a single fact with a reference number, whereas stating consent to sharing requires the depositor to know what the consent form said, and some forms may not address sharing at all.^11, 12^ No field for consent exists, so the field analysis cannot weigh this reason against the lack of a place. DUO provides terms for permitted uses,^32^ and in one evaluation its terms structured 118 of 123 data use limitations and all 52 research proposals.^78^ No record used DUO. DUO has no term for a ban on re-identification and leaves data subjects’ rights, among them withdrawal, outside its scope.^65, 67^

The audit measures what a user can see, not what participants consented to. Consent forms may say more than records, and they may be held by the depositing institution or, for EBRAINS, documented to the platform. In a sample of 98 OpenNeuro datasets, papers linked from the records stated consent to sharing for 4 datasets whose records did not. This estimate is uncertain in both directions, because doubtful wording was counted as stating consent and not every linked paper could be read (Methods).

Every rare-item label rests on the first author’s reading. A second coder, a co-author, agreed with it well for consent to sharing and the re-identification ban and poorly for scope of future use. That item had three marked sentences in the sample. The first author, not a third reader, settled the disagreements (Methods). The judgments and the reason for each revision are deposited.

Inclusion was decided by rules, which agreed with the first author on 37 of 40 datasets of a blind sample. Weighted by stratum, the disagreements correspond to about 113 wrongly excluded EBRAINS datasets (95% interval 21 to 354), so the EBRAINS shares in this paper may describe 90 datasets out of a larger number in scope. If 354 such datasets were added without a positive record, consent to sharing would be stated in 1.6% of datasets instead of 1.8% (Methods). The country of origin was resolved for 45% of OpenNeuro datasets, in favour of records that document ethics approval. We did not assess whether the GDPR applied to any dataset. Post-mortem and ex vivo tissue, archives that grant access only to approved projects and generalist repositories were outside the audit, and the results may not hold for them.

As brain data are pooled to train models, what participants consented to will have to be judged for many datasets at once. No place like the OpenNeuro ethics field exists yet for consent. Whether one would be filled in the same way is a question the repositories can answer.

## Materials and Methods

### Repositories and retrieval

We audited four repositories. OpenNeuro grew out of the OpenfMRI archive.^1, 35^ DANDI is an archive for neurophysiology data that standardizes them in Neurodata Without Borders^79^ and BIDS.^80^ EBRAINS is a European research infrastructure for brain research^81^ whose curated datasets are described in a Knowledge Graph that began in the Human Brain Project.^82^ Donders collections are held in the Radboud Data Repository, which was originally developed at the Donders Institute, and its repository policy sets their site-wide terms.^55^ We call these collections the Donders Repository and the repository that holds them the Radboud Data Repository. Data uploaded to OpenNeuro must pass validation against BIDS,^35^ which was defined for MRI and extended to magnetoencephalography (MEG), electroencephalography (EEG) and intracranial EEG.^49, 83–85^

We retrieved dataset metadata on 4 November 2026: OpenNeuro through its GraphQL API (README and dataset_description.json of the latest snapshot), DANDI through its REST API (draft metadata of public, non-empty dandisets), EBRAINS through the Knowledge Graph search API together with the data descriptor PDFs (retrieved for 57 of the 59 datasets in the corpus that list one), and the Donders Repository through DataCite (client delft.ru, data sharing collections). The retrieval scripts are deposited, and the raw responses are listed there with SHA-256 (Data Availability). DANDI records were read as draft metadata, which the archive shows on each dandiset page and which exists for every dandiset, including the 6 without a published version.

### Inclusion

We included datasets that contain individual-level recordings of the brain from living human participants: neuroimaging, EEG, MEG, near-infrared spectroscopy (NIRS), and intracranial or cellular electrophysiology, including tissue resected during surgery. Group-level atlases and maps derived from such recordings were excluded.

Rules applied these criteria to each repository (code_items.py). A dataset was taken as human data unless its name, description or ethics approval named an animal species and no word for people (OpenNeuro, Donders), its species field named no human or its description named organoids, cell lines or cultured cells (DANDI), or its preparation was post mortem, ex vivo or in vitro and its description did not say that the tissue was resected during surgery (EBRAINS). Phantom scans and placeholder datasets were excluded. A brain recording was read from the modality field where one exists (OpenNeuro, DANDI) and otherwise from the technique field and the description. In EBRAINS, atlases and probability, parcellation or functional maps were excluded unless the title described per-subject data. Supplementary Table S1 gives the counts at each step.

The rules were checked by hand on a random sample of 160 datasets drawn after the rules were written, 20 included and 20 excluded per repository (make_sheets_inclusion_fix.py, seed 20261125). The first author judged each dataset on the three criteria without seeing the rules’ decisions, and then looked again at the 16 datasets on which the two differed, with the rules’ decisions shown. Both judgments are kept (Supplementary Table S4). After the second look, the first author judged 77 of the 80 included datasets to be in scope, 2 to be group-level maps and 1 undecided, and 79 of the 80 excluded datasets to be out of scope. The first judgments put 69 of the included datasets in scope and 75 of the excluded datasets out of it, with 8 undecided. The one dataset excluded in error had been read as an animal study because its description used “cat” for a stimulus category. The rules were then corrected for this word, for the name of an ethics committee for human and animal experimentation, and for the titles of group-level maps, which added 3 datasets and removed 4. Reading the rules against the written criteria showed that the EBRAINS rule also excluded two recordings from surgically resected tissue listed as in vitro, and correcting it added 2 datasets. The counts in this paper are those of the corrected rules. The corrected rules were checked on a new blind sample of 5 included and 5 excluded datasets per repository, none from the first sample, together with the 5 datasets the corrections changed that the first author had not judged. All 5 matched, and 37 of the 40 matched: the first author judged 19 of the 20 included datasets in scope and 18 of the 20 excluded datasets out of scope. The three errors came from an empty species field in DANDI, an animal-care committee named beside the patients in an OpenNeuro ethics field, and microscopy of resected human tissue in EBRAINS. They were not corrected, so that the rules reported are those that were checked (Supplementary Table S4). By the item rules, none of the three records states a rare item, so correcting them would change one denominator each (OpenNeuro and EBRAINS one more, DANDI one fewer) and no count of positive records.

The rules read a recording from the modality field and so also took in recordings of the spinal cord. After the counts had been computed, the scope was narrowed from the nervous system to the brain. Every included dataset whose title or the first 3,000 characters of whose record named the spinal cord, the spine, a peripheral nerve, the retina or a cochlear implant, 49 in all, was listed by script (inclusion_sensitivity.py) and read by the first author. The 15 that recorded the spinal cord and not the brain, all in OpenNeuro, were excluded, and 4 whose records left the question open were kept (judgment_revisions_2026-11-30.csv). None of the 15 had a positive label for a rare item or an attached agreement. One of them had been judged in scope in the check above, when the scope was worded as recordings of the nervous system.

### Items and layers

Items and their operational definitions are given in Table 1. Conditions were coded in three layers. Layer 1 is the dataset record: README, description and metadata fields, and for EBRAINS the data descriptor. Other files inside a dataset are not part of it; consent documents among them were sought separately (below). Papers linked from a record were not read as part of it, because the record is what the repository itself presents with the dataset. To see what the record leaves out, the first author read the papers linked from 100 OpenNeuro datasets drawn at random (seed 20261126): the first DOI in the dataset description’s references, or else in the README, with a script extracting every sentence on consent, permission, sharing or withdrawal from the open full text in Europe PMC (make_sheets_review_2026-11-26.py). Papers that did not report the dataset, such as methods papers cited in a README, were set aside, and papers without open full text were read at the publisher where possible. Doubtful wording was counted as stating consent, so the count is an upper estimate. The first author also compared the DataCite description of 30 random Donders collections with their landing pages. Layer 2 is the licence or agreement attached to the dataset, read from the agreement texts.^57, 58^ Layer 3 is the platform’s site-wide terms, read from the versions in force on 5 and 6 November 2026: the OpenNeuro download agreement, terms and FAQ (source code at commit 53b0c39, 30 October 2026),^53, 61, 86^ DANDI Terms of Use v1.0.1 and General Policies v1.3.0,^54^ the EBRAINS General Terms of Use v1.0 and Access Policy v1.3,^51, 58^ and the Radboud Data Repository policy v1.0;^55^ the OpenNeuro user guide was read on 26 November 2026.^56^ Layers 1 and 2 vary by dataset. Layer 3 applies to every dataset a platform serves and is reported per repository. A condition is described as placed on the user when the user is asked to accept it as a term of access, through an account, a signed request or a click; DANDI’s terms state instead that use of the site denotes agreement. Whether any of them is enforceable was not examined. Consent documents inside datasets were sought on 27 November 2026 in the public file listings of OpenNeuro (Amazon S3, with the GraphQL interface as fallback) and DANDI, for 1,855 of the 1,857 datasets of these two repositories (OpenNeuro had deleted the other two; Results); participant folders and folders deeper than four levels were not opened. A script flagged two kinds of file: those whose path named consent, information for participants or patients, permission or assent, in eight languages, and documents in documentation or source-data folders. It retrieved those in a document format of at most 10 MB (consent_files.py). Apart from the two blank consent forms of ds008162, the 33 other flagged files, in 24 datasets, were named as READMEs, participant information tables and code documentation; their content was not coded, and the tables were not retrieved. EBRAINS and the Donders Repository offer no public file listing. DUO terms, the phrase data use ontology and references to Open Brain Consent were sought in the full record text with case-insensitive patterns (review2_analyses.py), so the upper bound for them depends on these patterns.

The access model of each dataset was derived from its licence and, for EBRAINS, its listed access level (code_items.py): datasets under embargo, and restricted datasets without a data use agreement, were counted as closed or embargoed, controlled datasets and those under a data use agreement as registered or controlled, and the rest by licence. Datasets with an empty licence field in OpenNeuro were counted as public domain, following OpenNeuro’s statement that all newly published datasets, and new versions of earlier ones, are released under CC0.^86^ Its earliest datasets could also be released under the Open Data Commons Public Domain Dedication and License (PDDL) or the Creative Commons Attribution licence (CC-BY),^86^ so a few of the 54 datasets counted in this way may carry an attribution licence. In EBRAINS, the data use agreement was attached to 39 of 41 controlled datasets, 11 of 17 embargoed datasets, 1 of 15 restricted datasets and none of the 17 datasets listed with free access.

### Coding and final judgments

Frequent items (ethics approval, consent mentioned, de-identification) were coded with text rules (code_items.py). For the rare items (consent to sharing, scope of future use, withdrawal of shared data, re-identification ban in the record), candidate sentences were extracted by script (extract_candidates.py). Each record was split into sentences, with hard-wrapped and numbered PDF lines joined, and a sentence was kept if it contained any term of a deliberately broad net (consent, agreement, permission, withdrawal, re-identification, contact, declining or opting out, reuse, secondary or future use; full list in the script). The net gave 567 sentences from 355 datasets on 6 November 2026, and 535 of them, from 333 datasets, belong to datasets in the final corpus.

The first author judged every candidate sentence, with the preceding and following sentence shown and without any automatic code. A script (flag_codebook.py) then applied each criterion of the written codebook to the judgments as entered and flagged cells for a second look, among them every positive judgment of the main machine-learning definition (206 cells across the sentence sheet and the machine-learning sheet). The first author decided each flag. The judgments as entered and every decided change, with its reason, are kept (judgment_revisions_2026-11-27.csv; 64 cells of the sentence judgments and 42 of the machine-learning check). The final labels are lists of datasets in manual_adjudication.py, and a script checks in both directions that they equal the judgments as entered plus the recorded revisions and two dataset-level decisions recorded with their sources (final_labels.py; dataset_level_decisions_2026-11-27.csv). The first author’s judgments are the final labels. Consent given by a parent or another authorised representative was counted as the participant’s consent, because the record does not show who had capacity to agree. A statement that consent was obtained in accordance with the Declaration of Helsinki, a named protocol or a cited paper was not counted, because it does not tell the user what participants consented to. A statement by the depositor that the data can be reused was not counted as a scope of future use, because it does not say what participants consented to. A statement that participants were free to withdraw from the study, or that some withdrew before or during data collection, was not counted for withdrawal, because it does not say whether data already shared can be withdrawn. Statements marked as ambiguous (“?”) count as negative in the main analysis and as positive in a sensitivity analysis. One EBRAINS statement of a scope of future use, that participants agreed to the use of their data in research publications, was judged on its full sentence, which the reading sheet had cut short.

### Validation

The item rules of code_items.py, applied to the same candidate sentences, served as a reproducible first pass. Against the final labels at the dataset level, the rules gave Cohen’s kappa^87^ 0.83 for consent to sharing (33 of 40 positive datasets found, 6 false positives), 0.67 for scope of future use (2 of 3 found, 1 false positive), and 0.85 for the re-identification ban in the record (11 of 13 found, 2 false positives). They flagged 4 datasets for withdrawal, none of which the first author confirmed. For each frequent-item rule, 14 of 15 rule-positive datasets were confirmed. Among datasets with near-miss sentences, the rules missed 0 of 15 (ethics approval), 1 of 15 (consent mentioned) and 4 of 15 (de-identification). The 4 of 15 is a rate among near misses, not a population miss rate.

Sentences outside the net were checked with a second probe (make_sheet_outside_net.py) that uses none of the net’s terms. It keeps sentences that combine a word for participants, a word for sharing and a word for approval, or that speak of other purposes, erasure of a person’s data, or tracing data back to a person. It found 120 sentences in 99 datasets, 102 of them in 81 datasets of the present corpus, which the first author judged on the same four questions. A positive judgment is a miss of the net. One sentence stated consent to sharing in a dataset the net had missed (ds002550,^88^ data of one participant withheld for lack of consent), and its label was added. One stated a ban on re-identification in a dataset already labelled positive, and three statements about removing identifying information were judged ambiguous for the ban and not counted. Because the definition of withdrawal also covers erasure and deletion, which the net does not name, every sentence of the records that names erasure, deletion or withdrawal together with a person or a request was listed by script (review2_analyses.py). The seven sentences found, six of them distinct, say that participants withdrew before or during data collection, that they were free to withdraw from the study, or that a depositor erased files; none was counted.

A second coder (M.C.S.V.) judged 186 candidate sentences in random order, blind to the first author’s labels and with the same codebook (make_sheet_second_coder.py). They comprised every candidate the first author had marked, three with an open codebook flag and a random sample of 120 others. The sample was drawn on 11 November 2026 from all 567 candidate sentences. The second coder read each sentence on its own and consulted the neighbouring sentences for four of them, whereas the first author saw the preceding and following sentence of every candidate; this difference may lower agreement. Agreement is reported per item as Cohen’s kappa,^87^ with ambiguous marks counted as not applicable and, in a sensitivity analysis, as applicable (agreement_second_coder.py). Because the sample over-represents the first author’s positives, agreement is also reported within each stratum. Kappa was 0.79 for consent to sharing (0.84 with ambiguous marks counted as applicable), 0.49 for scope of future use (0.49) and 0.88 for the re-identification ban, and neither coder marked a sentence for withdrawal. For consent to sharing, the coders agreed on 79% of the sentences the first author had marked and 99% of the random negatives. The sentences came from 156 datasets, of which 148 are in the corpus under the final inclusion rules; dataset-level figures are given for these 148. At the dataset level, kappa was 0.80, 0.49 and 0.96. The first author then looked again at the 24 sentence-item cells in which the two coders’ marks (positive, ambiguous or blank) differed, with both judgments shown, and changed 4 sentence labels, giving sentence-level kappa 0.80, 0.49 and 0.92 (Supplementary Table S4). Both sets of labels and the reasons for each change are in the deposited data (review_results.py). Because consent to sharing and scope of future use are rare, kappa depends heavily on their prevalence. Gwet’s AC1^89^ was 0.88, 0.99 and 0.98 and the prevalence-adjusted bias-adjusted kappa^90^ 0.85, 0.98 and 0.97 for the three items before the second look. For scope of future use, the two coders agreed on 1 of the 3 sentences that either of them marked. Positive specific agreement, which ignores the many sentences both coders left blank, was 0.83 for consent to sharing, 0.50 for scope of future use and 0.89 for the re-identification ban at the sentence level, and 0.85, 0.50 and 0.96 at the dataset level. Under the second coder’s labels, 35 of the 148 sampled datasets would state consent to sharing, against the first author’s 38 (31 in common). With the 2 positives decided after the sample was drawn, which the second coder did not see, that gives 37. The second coder marked 1 of the 120 random unmarked sentences, which across the 501 unmarked candidates of the 567 would add about 4 (95% interval 1–23) sentences (review2_analyses.py).

Weighted by the number of records each repository’s inclusion rules excluded or included (not counting the 15 spinal cord datasets excluded after reading), the three disagreements of the second inclusion check correspond to about 135 wrongly excluded datasets, 113 of them in EBRAINS (95% interval 21 to 354), and about 9 wrongly included ones; samples of five per stratum cannot bound these numbers more closely. The candidate net caught 15 sentences in 10 of the 567 EBRAINS records outside the corpus, and the item rules flagged none of them (inclusion_sensitivity.py). Under the codebook rules used for the census, none of the 15 states a rare item (judgment_revisions_2026-11-30.csv). They include four statements by depositors that the data could be reused and statements that consent was obtained, and the codebook counts neither kind. If 113 or 354 wrongly excluded datasets were added without a positive record, consent to sharing would be stated in 1.7% or 1.6% of datasets instead of 1.8%.

Records were not deduplicated, and data derived from collections other than the Human Connectome Project were not identified, so a dataset deposited twice, or derived from recordings shared elsewhere, counts once for each record. The net and the rules are in English. Of the 41 dandisets with a published version, the latest published version differed from the draft metadata in the description of one and in no ethics, licence or access condition coded here. OpenNeuro datasets were classified by their latest snapshot.

### Agreement and platform terms

The first author coded each clause of the agreements and of the platforms’ site-wide terms from the archived texts. Each coded clause was checked by script against the archived texts (policy_clauses.py), which lists every sentence that matches the clause and compares the result with the hand coding. Of 90 clause checks across 15 documents, two disagreed and were settled by reading. In one Donders agreement, the ethics clause is a warranty by the data provider, not a duty of the user. In DANDI’s policies, withdrawal refers to the removal of a dataset at its uploader’s request, which does not oblige users who already hold the data.

### Country of origin

The country of the depositing institution was matched to the Research Organization Registry^91^ through its API (version 2, queried in November 2026), from the ethics approval field, then from institution lines in the README, then from funding. A country from the funding statement names the funder, so results without these countries (120 EU/EEA and 310 US datasets) are also reported (review_analyses.py). EU/EEA here means the 27 member states with Iceland, Liechtenstein and Norway, so the United Kingdom and Switzerland are not included. Because the route reads the ethics field first, it favoured records that document ethics approval: ethics approval was documented in 52% of EU/EEA and 54% of US datasets but in 14% of datasets whose country was not resolved. For OpenNeuro we also took the last author of the first cited paper through Europe PMC,^92^ or the first author when no last-author affiliation was available (22 datasets). Where both routes gave a country (118 datasets), they agreed on the country in 86% and on EU/EEA status in 93%.

### Reuse

Europe PMC full text was searched for each accession with the query "<accession>" AND openneuro. The query finds open-access full texts that name the accession; papers that cite only a dataset DOI, or that are not open access, are missed. Papers whose title, abstract or keywords named a machine-learning method (supervised learning, learned predictive models, deep learning) were flagged. The first author checked 30 flagged and 30 unflagged papers against the full text. For each paper a script retrieved the open-access full text from the Europe PMC API, split it into sentences with their section titles, and kept the sentences that named the accession or OpenNeuro and the sentences from methods and results sections that named an analysis method from a fixed list, unsupervised methods included (ml_fulltext_evidence.py; SHA-256 of each text in the log). Five papers had no open full text and were read at the publisher. The first author judged each paper from these sentences, blind to the screen. The codebook check described under Coding was applied to these judgments as well. A wider definition that adds unsupervised clustering and independent component analysis is reported as a sensitivity analysis: 28 of 30 flagged and 13 of 30 unflagged papers qualified under it. It counts these methods only when they are part of the analysis, not when independent component analysis serves only to remove artefacts. The corrected share applies the two rates of the check to the screen share of all papers with a year of publication; its interval comes from a parametric bootstrap over the screen share and the two rates (10,000 draws). Restricted to the 51 checked papers that analysed the dataset they named, the screen’s two rates were 23 of 28 and 7 of 23, against 25 of 30 and 9 of 30 for all 60.

### Field analysis

For OpenNeuro, each dataset was classified by its creation date and by whether its latest snapshot filled the EthicsApprovals or the Funding field of dataset_description.json. Two dated events gave depositors a place to record ethics approval: the release of BIDS v1.3.0 (14 April 2020), which added the optional field,^69^ and the addition of an editable “Ethics Approvals” entry to OpenNeuro dataset pages (pull request 1888, merged 17 November 2020).^70^ For each outcome we fitted a segmented regression of the kind used in interrupted time-series analysis,^93, 94^ here in logistic form, with time from the break, a post-break indicator and their interaction. The OpenNeuro date was the main break and the BIDS date a sensitivity analysis. The funding field, which OpenNeuro displayed before the break, served as a control for general changes in metadata practice. The difference between the two fields was tested in a stacked model with standard errors clustered by dataset. Because a dataset is classified by its latest snapshot, later edits can fill the field after creation (field_effect.py). Datasets imported from OpenfMRI carry the date of their import as their creation date (the earliest is 12 October 2016); all datasets created before 10 September 2019, when the first of the three windows below begins, fall outside these windows. We retrieved the first snapshot of each dataset on 27 November 2026 (1,806 of 1,810; snapshots do not change) and repeated the analysis with the field as first deposited. With the field as first deposited, no dataset created before the BIDS release could have it, so a model over all years rests on these structural zeros, and it gave no step (0.96, 0.26–3.54). Sensitivity models (field_effect_sensitivity.py), all reported in Supplementary Table S3, read the field from the first snapshot, over all years or from the BIDS release on, or gave the seven months between the two dates a slope of their own. Others clustered standard errors by depositor (the surname of the last author in the BIDS author list, parsed from the list as written, so that different people with a common surname share a cluster; 1,001 clusters, the largest with 30 datasets), kept the earliest dataset of each depositor, left out one depositor at a time or adjusted for recording modality and depositor country. To separate the two events, datasets were also compared in three windows of 217 days, the interval between the two dates: before the BIDS release, between the two dates and after the OpenNeuro entry. The windows were compared directly in a model with standard errors clustered by depositor, with and without the depositor that contributed most fields filled at first deposit after the entry. The field analysis is exploratory, and its 28 model terms were not corrected for multiple comparisons. In Fig. 3, observed shares are drawn in six-month windows that start at the OpenNeuro date, so that no window spans it; Supplementary Table S3 gives calendar half-years. The break dates come from the BIDS release history and the OpenNeuro code history, not from the data.

**Fig. 3.**
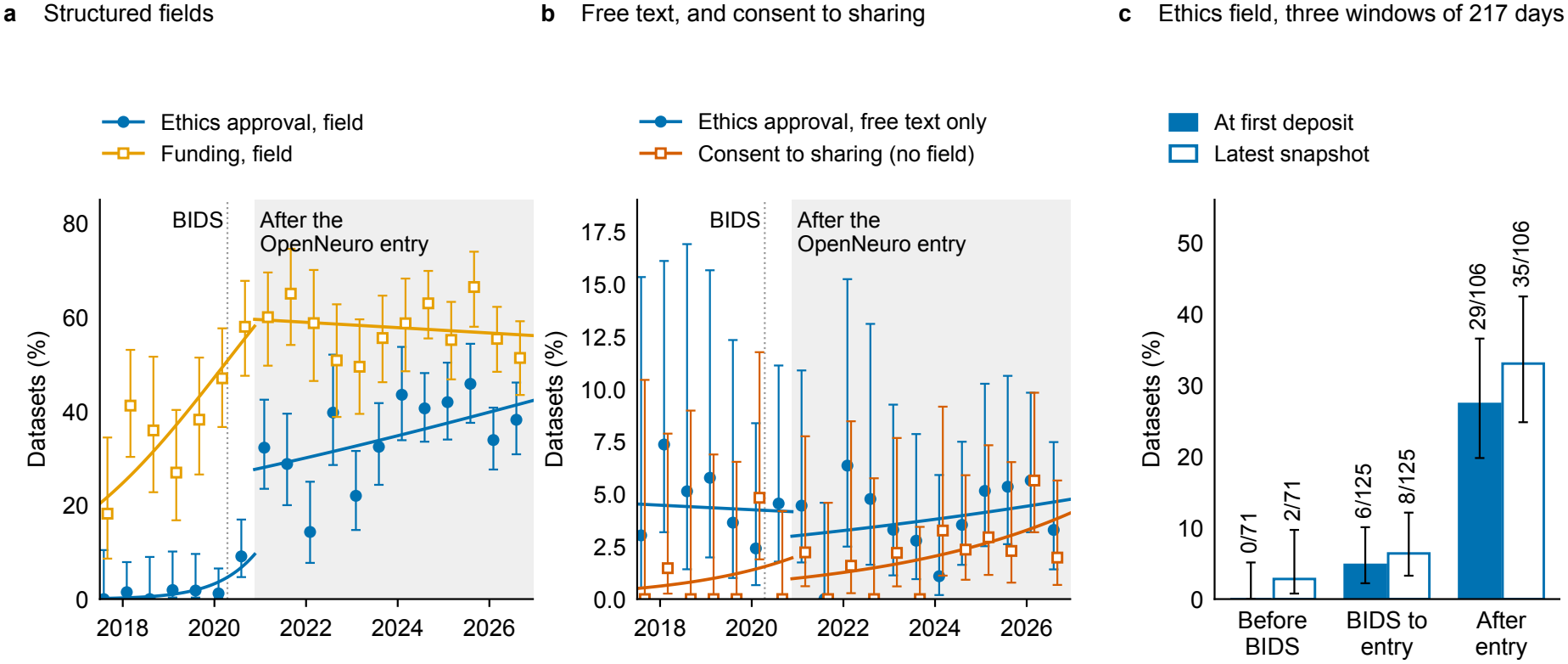
Recording of ethics approval, funding and consent to sharing in OpenNeuro, by date of creation. Share of audited OpenNeuro datasets by date of creation, (a) whose record states ethics approval in the EthicsApprovals field or funding in the Funding field, and (b) whose record states ethics approval only in free text or states consent to sharing, for which no field exists. In a and b, points are observed shares in six-month windows that start at the OpenNeuro date, so that no window spans it; windows with fewer than 30 datasets are omitted, and the 19 windows drawn hold 33 to 195 datasets each. Vertical bars are 95% Wilson intervals. Lines are predictions of a segmented logistic regression with the break at the addition of an “Ethics Approvals” entry to OpenNeuro dataset pages (17 November 2020), and the shaded area follows the break. The dotted line marks the release of BIDS v1.3.0, which defined the field (14 April 2020). In a and b, the fields are read from the latest snapshot. (c) Share of datasets with the ethics field filled at first deposit and in the latest snapshot, in the windows of 217 days before the BIDS release, between the two dates and after the OpenNeuro entry, with counts and 95% Wilson intervals; 11 of the 29 filled at first deposit in the last window came from one depositor. Odds ratios with 95% confidence intervals for both break dates, and every sensitivity model, including the field as first deposited, are in Supplementary Table S3.

### Derived data and metadata standards

Records that mentioned the Human Connectome Project (36 datasets) were read, and a dataset was counted as derived from it when the record said that the shared data were computed from Human Connectome Project data. A script lists every sentence that names the project and whether the record refers to its data use terms (make_sheet_hcp.py), and the first author judged each record. The project’s open-access data use terms were read on 6 November 2026 (terms dated 26 April 2013).^60^ The EBRAINS metadata schema was read from the openMINDS core repository: the v3 branch (commit 434e53f, 28 May 2025) and the newer v6 branch (commit ad00e1e, 21 October 2026),^68^ with the controlled terms from the openMINDS instances repository.^72^

### Statistics

Proportions carry 95% Wilson intervals.^95^ Differences across repositories were tested per item with a permutation chi-square test (10,000 permutations of repository labels). For items with at least 20 positives, the repository terms were also tested in a logistic model that includes the log number of characters in the record, since records differ in length (medians of about 1,425 characters in OpenNeuro, 431 in DANDI, 11,030 in EBRAINS and 1,355 in Donders). A repository without a positive record makes the ordinary model quasi-separated, and maximum likelihood estimates in a logistic model can then be infinite. Firth’s procedure gives finite estimates.^96^ We used Firth’s modified score, which in this model penalises the likelihood by the Jeffreys prior and does not depend on the maximum likelihood estimate being finite.^97^ The repository terms were tested with a penalised likelihood-ratio test, which compares the penalised log-likelihoods of the models with and without them (chi-square with 3 degrees of freedom), and the odds ratios in Supplementary Table S5 carry profile penalised likelihood intervals, which are often preferable to Wald intervals for this model.^96^ For consent to sharing, 38 of the 40 positive records are in OpenNeuro, so the length-adjusted model compares OpenNeuro with one positive record each in EBRAINS and Donders. These three contrasts against OpenNeuro were made after the overall test, and their intervals are also given at the 98.3% level (Bonferroni, 0.05 divided by three), because the false discovery rate applies to tests and not to intervals. Against OpenNeuro, the odds ratio for consent to sharing was 0.21 for EBRAINS (95% profile interval 0.02–0.91, or 0.01–1.19 at the adjusted level) and 0.43 for Donders (0.05–1.65); the estimate for DANDI, which has no positive record, carries no information. When EBRAINS length was measured without the data descriptor, the difference was smaller still (*p* = 0.67). To see whether the positive records came from a few laboratories, the last author in the author list of each positive OpenNeuro dataset description was taken as its depositor. One record gave no usable name. The check is rough, because author order in these lists is not standardised and the key is the surname. The repositories were audited in full, so the intervals and tests do not generalise from a sample to these repositories. They model each dataset as an independent outcome of the process that produces deposits, although datasets deposited by the same laboratory are not independent. The items are related measures and the analysis is exploratory, so we controlled the false discovery rate (Benjamini–Hochberg) within each family of tests:^98^ the seven items compared across repositories by permutation (six record items and the re-identification ban in the record or an attached agreement), the five with at least 20 positives in the length-adjusted model, and the items compared between EU/EEA and US datasets, with and without countries taken from funders. Items with no positive record in any group cannot be tested and were left out of their family. Bonferroni correction would control the chance of any false positive at a cost in power that an exploratory analysis does not need. Within OpenNeuro, EU/EEA and US datasets were compared with Fisher’s exact test per item, with Benjamini–Hochberg correction across the five items with at least one positive record. Where a cell is zero, the odds ratio and its interval add 0.5 to every cell. Site-wide terms take one value per repository and were not tested.

### Ethics

The study used public dataset metadata, data descriptors, terms of use and consent documents published inside datasets. No imaging or physiological data were downloaded and no participant was recruited or contacted. For one dataset without a README, its metadata files (dataset description, sidecar files, participant and event tables) were read to decide inclusion; its participant table lists participant numbers only. The files retrieved from inside datasets were READMEs and other documentation and two blank consent forms; participant information tables were not retrieved. The retrieved texts are kept with the audit materials and are not redistributed. Depositors’ names and affiliations, as published in the records, were used to resolve the country of the depositing institution; e-mail addresses in records served only as lookup keys and are removed from the released files. No other personal data were processed. The study was not research with human participants, and no ethics review was sought.

## Data Availability

The data and code are deposited at Zenodo (version 1.0.1, https://doi.org/10.5281/zenodo.24959783),^99^ the data under a Creative Commons Attribution 4.0 licence and the code under the MIT licence. The table 04_analysis/coded.csv has one row for each of the 3,710 records retrieved, with the version read (the OpenNeuro snapshot, DANDI draft metadata, the EBRAINS dataset version, the Donders DataCite record), the three inclusion criteria, the licence and access model, the conditions of the attached agreement and the text-rule codes; the audit uses the 2,173 rows that meet all three criteria. The folder 05_validation/ holds every candidate sentence with the first author’s final label, the judgment sheets, the revisions with their reasons, the second coder’s sheet, the sheets and answer keys of the inclusion checks, the reading of datasets that might not record the brain, and the sheets of the checks of linked papers and Donders landing pages. The files 04_analysis/results_* (CSV and text) give every number, table and figure in this paper, and coded_with_country.csv and reuse_mentions_coded.csv give the country of origin and the reuse data. openneuro_first_snapshot_fields.csv gives the fields of each OpenNeuro dataset as first deposited. The repository responses, EBRAINS data descriptors, data use agreements and platform terms read for the audit were written by others and are not redistributed. MANIFEST_third_party.csv lists each with its source and SHA-256, so that the same text can be retrieved and checked. The analyses that search record text need these records retrieved again. The README of the deposit describes each column of coded.csv. The judgment files quote only the record sentences that were judged. Full texts of papers retrieved from Europe PMC are not redistributed; their SHA-256 hashes are in the logs.

## Code Availability

All scripts for retrieval, coding, candidate extraction, analysis, judgment sheets, tables and figures are in the same deposit,^99^ under the MIT licence, with a README that gives the order in which to run them. The deposit is an archived release of the GitHub repository https: //github.com/choijeyoon/brain-consent-records-audit. The scripts were run with Python 3.11.5, pandas 3.0.1, NumPy 1.26.4, SciPy 1.17.1, statsmodels 0.14.6, scikit-learn 1.8.0, Matplotlib 3.10.9 and openpyxl 3.1.5, as listed in the file requirements.txt. Scripts named in Methods are in 04_analysis/ or 05_validation/scripts/ of the deposit. Random samples use fixed seeds, given in the scripts and in Methods.

## Declaration of AI use

Claude (Anthropic; Claude Opus 5.5) was used under the first author’s direction to assist with the analysis code and to revise the text. The authors checked all code and output and are accountable for the content. Both coders made their judgments without AI assistance, and every label, coded clause and classification in the results was set by the first author.

## Supporting information

**S1 Appendix. Supplementary tables.** Table S1, inclusion by repository. Table S2, OpenNeuro datasets from institutions in the EU or EEA and in the United States. Table S3, recording of ethics approval, funding and consent to sharing in OpenNeuro, by half-year of dataset creation, with the segmented regression models. Table S4, validation. Table S5, consent to sharing by repository, given record length.

